# Autophagic clearance of SOD1 aggregates by CCT6 alleviates ALS pathology

**DOI:** 10.64898/2026.12.11.773445

**Authors:** Xinyu Ma, Yulin Chen, Xi Ma, Rui Hua, Zhining Xing, Min Zhang, Liang Ge

**Author notes:** These authors contributed equally (Xinyu Ma, Yulin Chen).

## Abstract

Amyotrophic lateral sclerosis (ALS) is a fatal neurodegenerative disease marked by progressive motor neuron loss and accumulation of misfolded protein aggregates, including mutant superoxide dismutase 1 (SOD1), a common cause of familial ALS. Strategies to selectively remove toxic SOD1 aggregates while sparing normal protein have remained elusive. Here, we identify the chaperonin subunit CCT6 as a potent aggrephagy receptor that specifically targets mutant SOD1^G93A^ for autophagic degradation. CCT6 binds misfolded SOD1^G93A^ and recruits LC3-positive autophagosomes via a noncanonical LIR motif. Disruption of this motif via mutation (I515A) abolishes LC3 interaction and aggregate clearance. In SOD1^G93A^ mice, adeno-associated virus–mediated CCT6 expression markedly reduces insoluble SOD1 aggregates, preserves motor neurons and neuromuscular junctions, suppresses neuroinflammation, and improves motor function and survival. Single-nucleus RNA profiling reveals that CCT6 remodels the spinal cord cellular landscape, expanding homeostatic glial populations and attenuating microglia-driven pathological signaling. These findings establish CCT6 as a selective aggrephagy receptor for SOD1 aggregates that mitigates proteotoxicity and neuroinflammation, highlighting its potential as a therapeutic target for SOD1-linked ALS.

## Introduction

Amyotrophic lateral sclerosis (ALS) is the most prevalent adult-onset motor neuron disease, characterized by progressive degeneration of upper motor neurons in the motor cortex and lower motor neurons in the brainstem and spinal cord. This progressive neurodegeneration leads to skeletal muscle denervation, atrophy, paralysis, and ultimately death^1^. While the majority of ALS cases are sporadic, approximately 10% are familial, with over 30 genes associated with disease pathogenesis. Mutations in the superoxide dismutase 1 (SOD1) gene were the first identified genetic cause of ALS and account for roughly 20% of familial cases^2^.

A unifying hallmark of both sporadic and familial ALS is the cytoplasmic accumulation of misfolded proteins into aggregates, with mutant SOD1, such as G93A, representing a major component. Although gene-silencing therapies targeting SOD1, such as the FDA– and EMA-approved antisense oligonucleotide Tofersen, show promise for familial ALS by reducing mutant SOD1 production, they cannot eliminate preformed toxic aggregates that continually damage motor neurons^3,4^. This limitation highlights the need for strategies that effectively remove mutant SOD1 aggregates.

The clearance of mutant SOD1 aggregates is mediated by aggrephagy, a selective autophagy process in which misfolded proteins are recognized by autophagy receptors, including p62, NBR1, TAX1BP1, OPTN, TOLLIP, and CCT2, and delivered to LC3-decorated autophagosomes for degradation^5–10^. Genetic studies in multicellular organisms have revealed that aggrephagy is a highly regulated process involving cargo-specific receptor mechanisms^11^. Given the complex biophysical and biochemical nature of protein aggregates, receptor efficiency may vary^12,13^. Among the known selective autophagy receptors, OPTN has been shown to promote SOD1 aggregate clearance and modestly extend survival in SOD1 mouse models. However, these benefits have been demonstrated only when OPTN is administered before symptom onset^14^. This limitation highlights the need for mechanisms that can selectively eliminate pathogenic protein aggregates after their accumulation and, critically, for therapeutic strategies that remain effective following symptom onset, when most patients with ALS are diagnosed only after substantial motor dysfunction has already developed.

## Results

### Identification of CCT6 as a SOD1^G93A^ clearance factor

To identify a potent autophagy receptor for clearing mutant SOD1 aggregates, we employed TurboID-mediated proximity labeling using SH-SY5Y cells stably expressing either wild-type SOD1 or the G93A mutant fused to TurboID. Biotinylated interactors were enriched using streptavidin magnetic beads and subsequently analyzed by mass spectrometry (Figure 1A). Notably, SOD1^G93A^ exhibited extensive self-labeling compared to SOD1^WT^, suggesting an increased self-association consistent with its enhanced aggregation propensity (Figure 1B).

**Figure 1.**
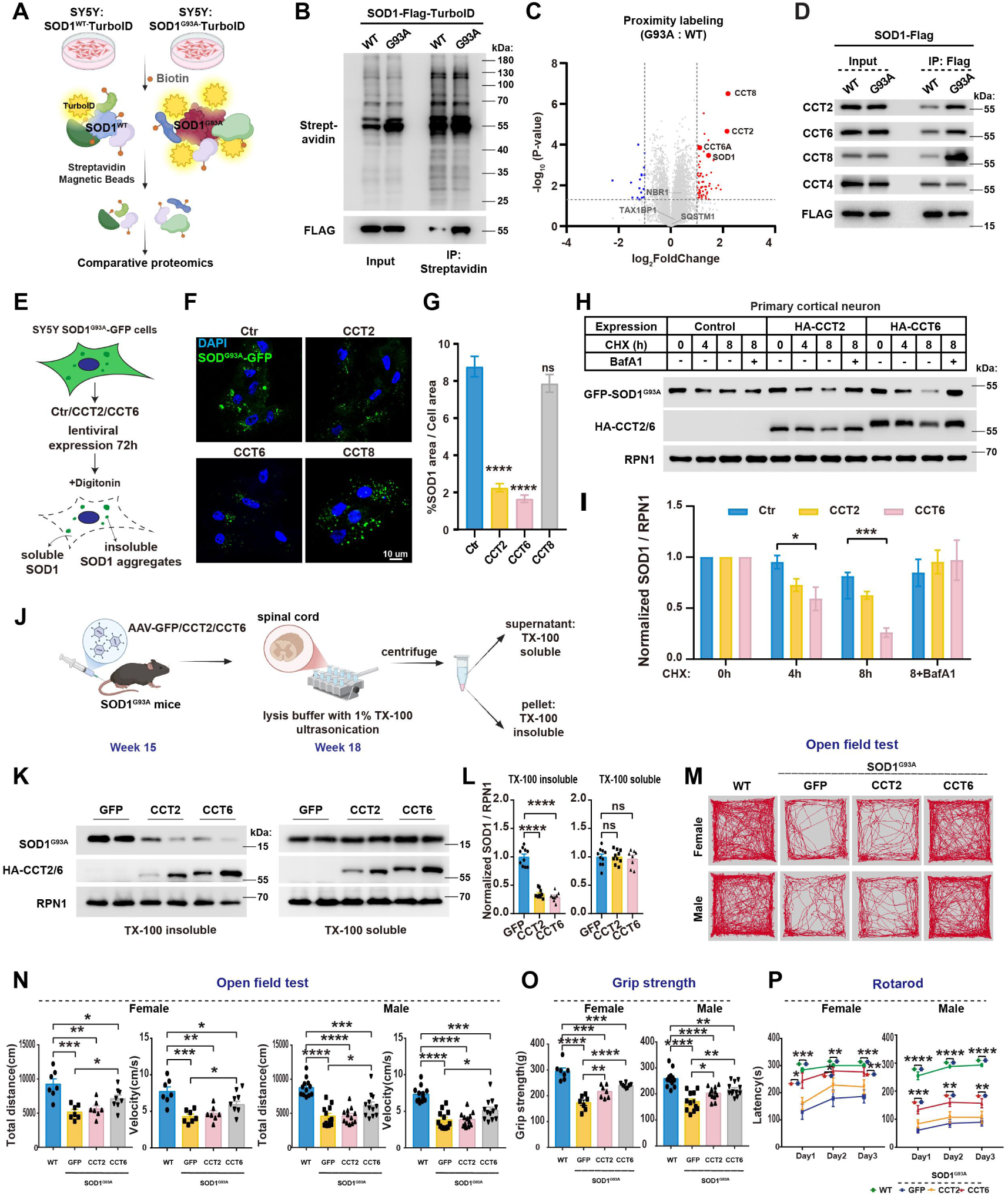
CCT6 promotes SOD1^G93A^ degradation and improves ALS phenotypes. **(A)** Schematic diagram of TurboID-mediated proximity labeling for comparative proteomics. Created in BioRender. **(B)** Western blot analysis for the immunoprecipitation samples of TurboID-mediated proximity labeling. These samples were used for subsequent mass spectrometry analysis. **(C)** Volcano Plot showing the different protein enrichment in SOD1^G93A^ and SOD1^WT^ groups. **(D)** co-IP analysis of the interaction between SOD1^WT^ or SOD1^G93A^ with TRiC subunits. **(E)** Schematic diagram of in vitro reconstitution system for visualizing aggregate clearance in SY5Y. **(F)** Immunofluorescence of SY5Y co-expressing SOD1^G93A^-GFP and CCT2 or CCT6. The cells were permeabilized with digitonin before fixation. **(G)** Quantification of normalized SOD1^G93A^-GFP per unit cell area (mean ± SEM). p values were calculated with two-tailed t test (three independent experiments). **(H)** Turnover of the SOD1^G93A^ in CHX chase assay with CCT2 or CCT6 expression in primary cortical neuron. **(I)** Quantification of normalized SOD1^G93A^ (mean ± SEM). p values were calculated with two-way ANOVA (three independent experiments). **(J)** Schematic diagram of expressing Ctr/CCT2/CCT6 in SOD1^G93A^ mice and extracting TX-100-insoluble and soluble components from spinal cord. Created in BioRender. **(K)** Immunoblot of TX-100-insoluble and soluble SOD1^G93A^ fraction within the spinal cord from AAV-GFP– or AAV-CCT2/CCT6-injected SOD1^G93A^ mice 3 weeks post AAV injection. Two mice were shown in each AAV-injected group. **(L)** Quantification of normalized SOD1^G93A^ protein. n=4-5 for female; n=4-5 for male. Data are shown as mean ± SEM, p-values were calculated with two-tailed t-test. **(M)** Path tracking in open field test of SOD1^G93A^ mice after AAV administration. The video recording time for each trial is 20 minutes. **(N)** Open field test showed the total distance and velocity in SOD1^G93A^ mice after AAV administration, n=12 for male; n=7-8 for female. Data are shown as mean ± SEM, p-values were calculated with two-tailed t-test. **(O)** Grip strength test in SOD1^G93A^ mice after AAV administration, n=12 for male; n=7-8 for female. Data are shown as mean ± SEM, p-values were calculated with two-tailed t-test. **(P)** Latency to fall from the accelerating rotarod in SOD1^G93A^ mice after AAV administration, n=12 for male; n=7-8 for female. Data are shown as mean ± SEM, p-values were calculated with two-tailed t-test. *p < 0.05, **p < 0.01, ***p < 0.001, ****p < 0.0001.

Mass spectrometry analysis revealed that canonical autophagy receptors, including p62, NBR1, and TAX1BP1, were not significantly enriched in the SOD1 mutant group. Instead, among the proteins enriched in the SOD1^G93A^ interactome, three belonged to the chaperonin-containing TCP1 (CCT) family, namely CCT2, CCT6, and CCT8 (Figure 1C and Supplementary Table 1). We therefore prioritized these three proteins for further investigation, as this complex plays a central role in protein quality control. Co-immunoprecipitation (co-IP) validated these interactions, demonstrating that CCT2, CCT6, and CCT8 associated more strongly with SOD1^G93A^ than with SOD1^WT^, whereas CCT4, used as a control, showed no differential interaction (Figure 1D).

We next compared CCT2, CCT6, and CCT8 for their ability to promote SOD1^G93A^ degradation using cycloheximide (CHX) chase assays across multiple neural cell lines, including SH-SY5Y, HMC3, SVG P12, and primary cortical neurons. CCT6 most effectively accelerated lysosome-dependent turnover of SOD1^G93A^, whereas CCT2 or CCT8 showed moderate or negligible effects (Figure 1H, I and Fig. S1A-F). In a cell imaging assay of digitonin permeabilization to remove soluble SOD1^G93A^, CCT6 expression markedly reduced insoluble SOD1^G93A^ puncta, confirming its potent capacity to promote aggregate clearance (Figure 1E-G). Genetic ablation of the essential autophagy gene ATG5 abolished CCT2– or CCT6-mediated degradation of SOD1^G93A^, indicating that the clearance activity is dependent on functional autophagy (Fig.S1G, H).

### In vivo efficacy of CCT6 in SOD1^G93A^ transgenic ALS mice

To assess the in vivo function of these CCT subunits in ALS pathogenesis, we expressed CCT2 or CCT6 in the spinal cords of SOD1^G93A^ transgenic ALS mice using AAV-mediated delivery. Expression of either subunit markedly reduced the levels of TX-100–insoluble SOD1^G93A^ in the spinal cord, with CCT6 exhibiting a more pronounced effect, while the levels of soluble SOD1^G93A^ remained largely unchanged (Figure 1J-L).

Motor function analyses further demonstrated that AAV-mediated CCT6 expression significantly improved motor performance in SOD1^G93A^ mice. Open-field assays revealed increased spontaneous locomotor activity (Figure 1M, N); grip strength measurements showed enhanced neuromuscular function (Figure 1O); and rotarod testing demonstrated prolonged motor endurance (Figure 1P). CCT6 has a beneficial effect in both sexes, with female mice showing a more pronounced improvement. In contrast, CCT2 expression only partially preserved grip strength and failed to significantly improve spontaneous locomotion or rotarod performance, likely due to its weaker capacity to clear mutant SOD1 aggregates. Given the robust and consistent efficacy of CCT6 in promoting SOD1^G93A^ clearance across multiple neural cell types, together with its substantial rescue of motor deficits in SOD1^G93A^ mice, we focused subsequent analyses on CCT6.

### CCT6 functions as an aggrephagy receptor for SOD1^G93A^

To investigate the mechanism by which CCT6 promotes SOD1^G93A^ clearance, we first assessed the dependency on autophagy machinery. Knockdown of CCT6 in SH-SY5Y and primary neurons completely abolished SOD1^G93A^ degradation, even in the presence of the autophagy inducer rapamycin (Figure 2A, B). Re-expression of wild-type CCT6 restored aggregate clearance, confirming its essential role. Importantly, neither knockdown nor overexpression of CCT6 affected global autophagic flux, as determined by LC3-II accumulation and p62 turnover assays, indicating a selective action on mutant SOD1 aggregates (Figure 2C, D).

**Figure 2.**
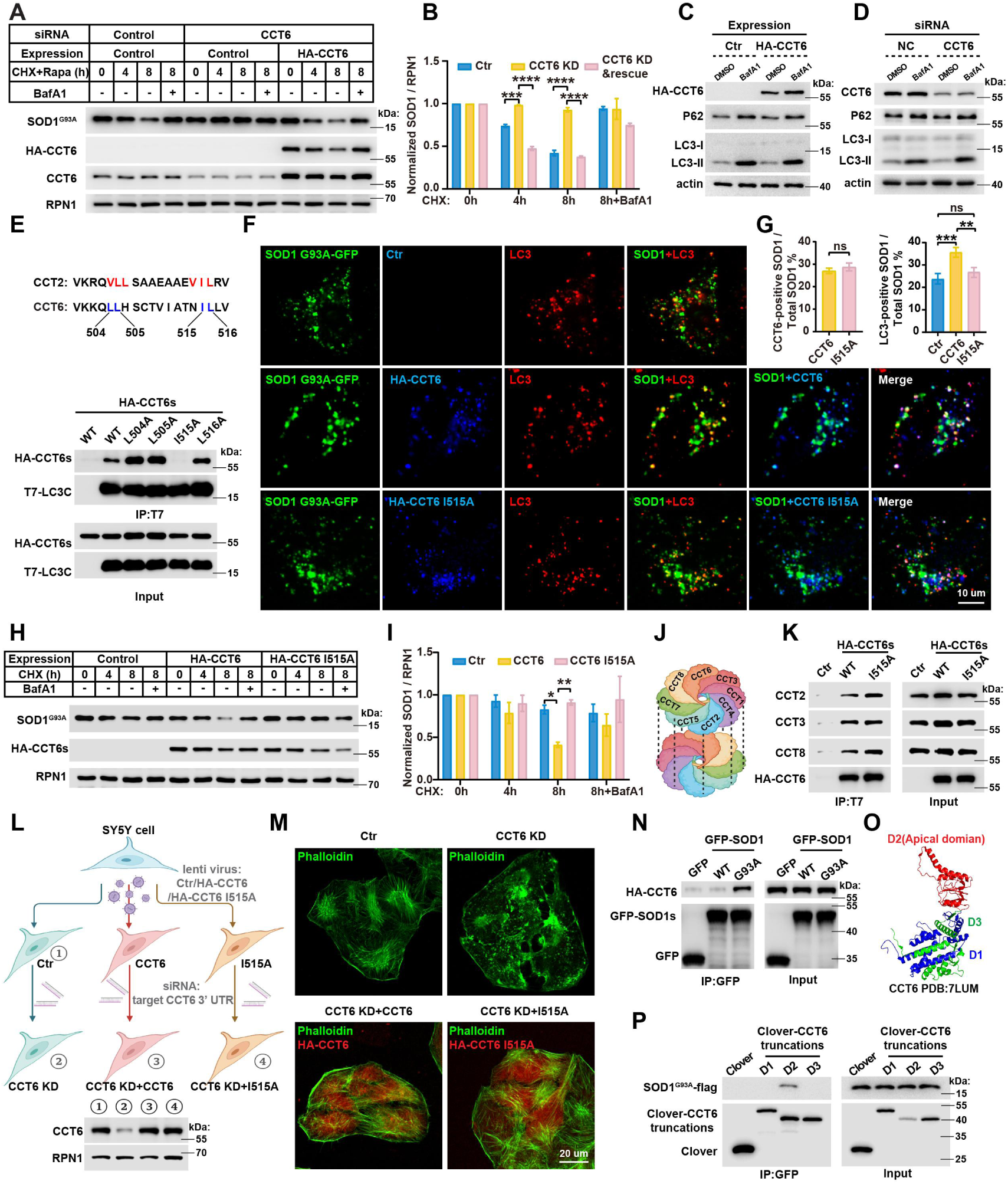
CCT6 acts as an aggrephagy receptor for SOD1^G93A^ degradation. **(A)** Turnover of the SOD1^G93A^ in CHX chase assay with or without CCT6 expression in SY5Y ablating gene *CCT6* or not. **(B)** Quantification of the normalized SOD1^G93A^ (mean ± SEM). p values were calculated with two-way ANOVA (three independent experiments). **(C)** Immunoblot showing effect of overexpression of CCT6 on autophagic flux. **(D)** Immunoblot showing effect of kockdown of CCT6 on autophagic flux. **(E)** Sequence alignment of CCT6 homologous to CCT2’s LC3-interacting VLIR motif and co-IP analysis of different CCT6 variants with LC3C. **(F)** Immunofluorescence of SY5Y co-expressing SOD1^G93A^-GFP and HA-CCT6 or HA-CCT6 I515A with anti-HA and LC3 antibodies. The cells were permeabilized with digitonin before fixation. **(G)** Quantification of the LC3-SOD1^G93A^ and CCT6-SOD1^G93A^colocalization (mean ± SEM). p valueswere calculated with two-way ANOVA (50 cells from three independent experiments). **(H)** Turnover of the SOD1^G93A^ in CHX chase assay with CCT6 or I515A in SH-SY5Y cells. **(I)** Quantification of the normalized SOD1^G93A^ mutants in CHX chase assay (mean ± SEM). p values were calculated with two-way ANOVA (three independent experiments). **(J)** Diagram showing the arrangement of the TRiC subunits. Created in BioRender. **(K)** co-IP analysis of CCT6 WT or I515A mutant with other TRiC subunits. **(L)** Schematic diagram for establishing the SY5Y cell line for detecting the function of CCT6 folding substrates. Created in BioRender. **(M)** F-actin staining was performed using phalloidin conjugates to examine the folding function of CCT6 WT and I515A toward its substrates. **(N)** CoIP analysis of CCT6 with SOD1^WT^ or SOD1^G93A^ in 293T. The data are representative of three independent experiments. **(O)** Structure (PDB: 7LUM), domains and truncations of CCT6. **(P)** co-IP analysis of CCT6 truncations with SOD1^G93A^. *p < 0.05, **p < 0.01, ***p < 0.001, ****p < 0.0001.

We next investigated the molecular basis underlying the selective recognition of SOD1^G93A^ by CCT6. Consistent with the paradigm that autophagy receptors engage LC3 family members through LIR motifs^15^, Co-IP assays revealed that CCT6 interacts with members of the LC3 family, particularly LC3C, through a C-terminal VLIR-like motif, analogous to that identified in CCT2^10^. A single-point mutation within this motif (I515A) completely abolished LC3 binding. Consistently, the mutant failed to recruit autophagosomes to SOD1^G93A^ aggregates and was unable to promote their degradation, highlighting the essential role of LC3 interaction in the aggrephagy receptor function of CCT6 (Figure 2E–I). Notably, the I515A mutation neither disrupted interactions with the TRiC complex (Figure 2J, K) nor impaired the canonical chaperone activity of CCT6, as the mutant fully rescued F-actin assembly defects in CCT6-deficient cells (Figure 2L, M). These findings indicate that the mutation selectively abolishes the autophagic receptor function of CCT6 while preserving its chaperonin activity.

CCT6 associated with SOD1^G93A^ but not SOD1^WT^, consistent with selective recognition of misfolded protein (Figure 2N). Mapping the binding site of SOD1^G93A^ to the apical domain (D2) of CCT6 further confirmed its substrate specificity, as the apical domain is the canonical substrate-binding region of chaperonins^16^ (Figure 2O, P). These results indicate that CCT6 acts as a selective aggrephagy receptor, bridging misfolded SOD1^G93A^ to LC3-positive autophagosomes.

### CCT6-mediated aggrephagy restores neuronal homeostasis and motor neural function in SOD1^G93A^ transgenic mice

We next assessed the functional consequences of CCT6-mediated aggrephagy on neuronal performance. Primary cortical neurons transfected with SOD1^G93A^ exhibited reduced dendritic spine density, fragmented mitochondria, increased reactive oxygen species (ROS), and decreased cell viability. Expression of wild-type CCT6 restored dendritic spine density to near-normal levels, improved mitochondrial morphology and length, reduced ROS accumulation, and rescued neuronal viability (Figure 3A-G). In contrast, CCT6 I515A mutant failed to confer these protective effects, demonstrating that CCT6-mediated aggrephagy is necessary for the functional rescue.

**Figure 3.**
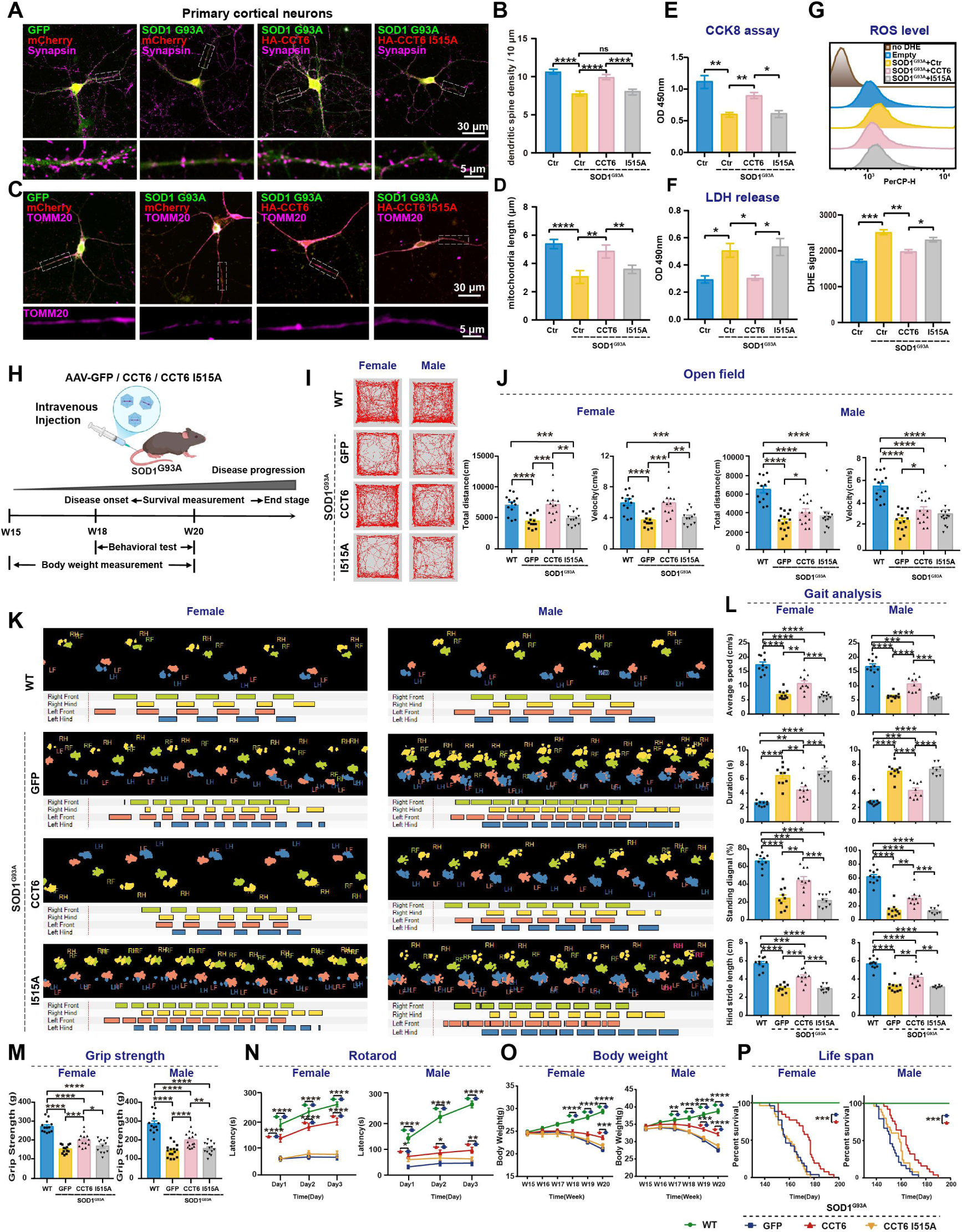
CCT6 alleviates the cytotoxicity of SOD1^G93A^ and the ALS mice phenotype through its autophagy receptor function. **(A)** Immunofluorescence of primary neurons co-expressing GFP or SOD1^G93A^-GFP and HA-CCT6 or HA-CCT6 I515A with anti-HA and synapsin antibodies to observe the morphology of the dendrite spine. **(B)** Quantification of the dendrite spine density per 10μm (mean ± SEM). p-values were calculated with two-tailed t-test (50 dendrites from three independent experiments). **(C)** Immunofluorescence of primary neurons co-expressing GFP or SOD1^G93A^-GFP and HA-CCT6 or HA-CCT6 I515A with anti-HA and TOMM20 antibodies to observe the mitochondrial morphology. **(D)** Quantification of the mitochondrial length (mean ± SEM). p-values were calculated with two-tailed t-test (20 cells from three independent experiments). **(E-G)** Measurement cell viability **(E)**, LDH release **(F)** and ROS level **(G)** of primary neurons co-expressing GFP or SOD1^G93A^-GFP and HA-CCT6 or HA-CCT6 I515A. p-values were calculated with two-tailed t-test (three independent experiments). **(H)** Schematic diagram of the intravenous injection(IV) at postnatal week 15 (one week post-symptom onset) and timeline of the experimental process. Created in BioRender. **(I)** Path tracking in open field test of SOD1^G93A^ mice after AAV administration. The video recording time for each trial is 20 minutes. **(J)** Open field test showed the total distance and velocity in SOD1^G93A^ mice after AAV administration, n=14-15 for male; n=12-13 for female. Data are shown as mean ± SEM, p-values were calculated with two-tailed t-test. **(K)** Representative CatWalk gait traces from female and male WT mice and SOD1^G93A^ mice expressing GFP, CCT6 or the CCT6-I515A mutant. Colored paw prints denote the right front (RF), right hind (RH), left front (LF) and left hind (LH) paws, with the corresponding paw-contact sequences shown below each trace. **(L)** Quantification of CatWalk gait parameters in female and male mice, including average speed, run duration, standing diagonal and hind-limb stride length. n=8-11 for male; n=10 for female. Data are shown as mean ± SEM. P values were calculated using two-tailed t-tests. **(M)** Grip strength test in SOD1^G93A^ mice after AAV administration, n=13-15 for male; n=12-13 for female. Data are shown as mean ± SEM, p-values were calculated with two-tailed t-test. **(N)** Latency to fall from the accelerating rotarod in SOD1^G93A^ mice after AAV administration, n=14-15 for male; n=12-13 for female. Data are shown as mean ± SEM, p-values were calculated with two-tailed t-test. **(O)** Measurement in bodyweight of SOD1^G93A^ mice after AAV administration.n=33-34 for male; n=31-35 for female. Data are shown as mean ± SEM, p-values were calculated with two-tailed t-test. **(P)** Kaplan-Meier survival curves in SOD1^G93A^ mice after AAV administration, n=23-25 for male; n=26-28 for female. p-values were calculated with Log-rank (Mantel-Cox) test. *p < 0.05, **p < 0.01, ***p < 0.001, ****p < 0.0001.

To evaluate whether CCT6-mediated aggrephagy could alleviate SOD1^G93A^ pathology in vivo, we administered AAV-CCT6 or AAV-CCT6 I515A systemically to SOD1^G93A^ transgenic mice. CCT6 expression significantly improved motor performance in open field, gait analysis, grip strength, and rotarod tests, in both sexes, with female mice exhibiting a more pronounced improvement (Figure 3H-N). Moreover, CCT6 partially reversed the progressive weight loss observed in SOD1^G93A^ mice and significantly extended their lifespan (half life from 157 to 176.5 for female, and 151 to 164 for male) (Figure 3O, P). In contrast, expression of aggrephagy-deficient CCT6 ^I515A^ failed to reduce aggregates or improve behavioral performance, underscoring the necessity of aggrephagy function for in vivo therapeutic efficacy.

These findings establish that CCT6 functions as a selective aggrephagy receptor: it recognizes misfolded SOD1^G93A^, recruits LC3-positive autophagosomes via the VLIR motif, and mediates autophagic clearance. Both in vitro and in vivo experiments confirm that this pathway is essential for restoring neuronal homeostasis and improving ALS-relevant phenotypes.

### CCT6-mediated aggrephagy attenuates proteotoxicity, neuromuscular pathology, and neuroinflammation

To determine whether CCT6-mediated clearance of SOD1^G93A^ aggregates alleviates proteotoxicity, we examined insoluble protein accumulation and fibril formation. In SOD1^G93A^ transgenic mice, expression of CCT6 markedly reduced the levels of TX-100–insoluble SOD1^G93A^ in spinal cord tissue, whereas the LC3-binding–deficient mutant CCT6 ^I515A^ exhibited no detectable effect (Figure 4A,B). Thioflavin T (ThT) assays further demonstrated that CCT6 delayed the kinetics of SOD1^G93A^ fibril formation, indicating a reduction in fibril-seeding–competent SOD1^G93A^ species and further supporting CCT6’s role in aggregate clearance (Figure 4C,D). Consistently, immunofluorescence analysis revealed a marked decrease in ThT-positive aggregates following CCT6 but not CCT6 ^I515A^ expression (Figure 4E,F).

**Figure 4.**
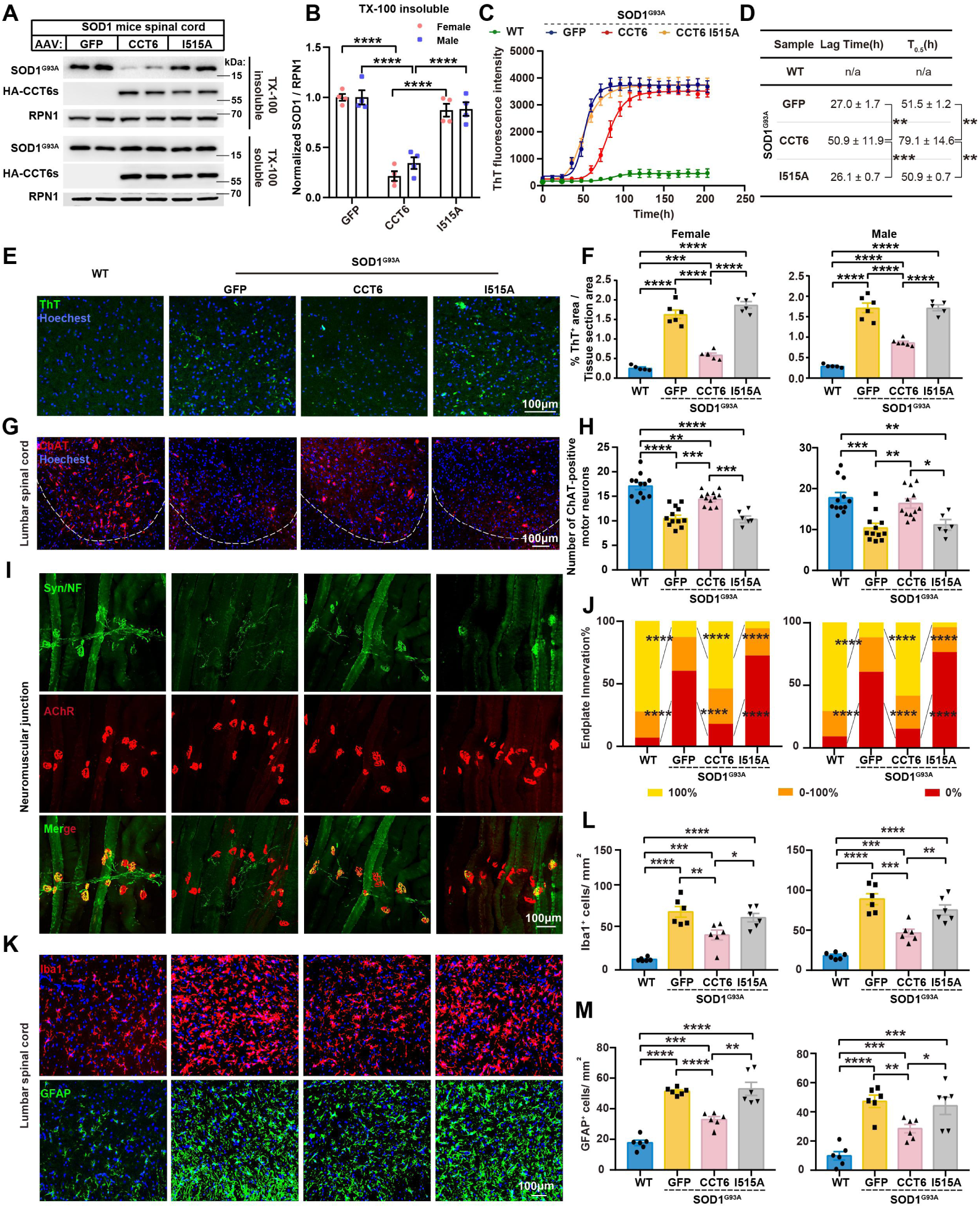
CCT6-mediated aggrephagy attenuates proteotoxicity, motor neuron toxicity, neuromuscular pathology, and neuroinflammation in SOD1^G93A^ mice. **(A)** Immunoblot of TX-100-insoluble and soluble SOD1^G93A^ fraction within the spinal cord from AAV-GFP– or AAV-CCT6/CCT6 I515A-injected SOD1^G93A^ mice 3 weeks post AAV injection. Two mice were shown in each AAV-injected group. **(B)** Quantification of normalized SOD1^G93A^ protein. n=4 for female; n=4 for male. Data are shown as mean ± SEM, p-values were calculated with two-tailed t-test. **(C)** Formation of fibrils are reported as ThT fluorescence intensity shown as a function of time. n=3 for female; n=3 for male. **(D)** Summary of lag times of SOD1 fibrillization for seeded reactions. Data are shown as mean±SEM, p-values were calculated with two-tailed t-test. **(E)** Immunofluorescence images of ThT^+^ fibers in the transverse section of the lumbar spinal cord. **(F)** Quantification of the ration of ThT^+^ area within tissue section of the lumbar spinal cord. n=6-7 for both male and female. Data are shown as mean±SEM, p-values were calculated with two-tailed t-test. **(G)** Immunofluorescence images of ChAT^+^ motor neurons in the ventral horn of transverse section of the lumbar spinal cord to mark survival motor neurons. **(H)** Quantification of the number of ChAT^+^ motor neurons in the ventral horn of lumbar spinal cord. n=6-12 for both male and female. Data are shown as mean ± SEM, p-values were calculated with two-tailed t-test. **(I)** Immunofluorescence images of neuromuscular junction in gastrocnemius muscle. **(J)** Quantification of endplate innervation percentage in the gastrocnemius muscle. 100% represents fully innervated NMJ, 0-100% represents partially innervated and 0% represents denervated. n=6-12 for both male and female. Data are shown as mean ± SEM, p-values were calculated with two-way ANOVA. **(K)** Immunofluorescence images of Iba1+ and GFAP^+^ cell in the lumbar spinal cord. **(L-M)** Quantification of the number of Iba1^+^ and GFAP^+^ cell in the ventral horn of lumbar spinal cord. n=6 for both male and female. Data are shown as mean ± SEM, p-values were calculated with two-tailed t-test. *p < 0.05, **p < 0.01, ***p < 0.001, ****p < 0.0001.

CCT6 expression preserved spinal cord motor neurons, as evidenced by ChAT immunostaining, and maintained neuromuscular junctions (NMJs) integrity in gastrocnemius muscles (Figure 4G-J). Quantification indicated a significant increase in fully innervated NMJs compared to control or CCT6 ^I515A^-treated mice.

Given that protein aggregation often triggers neuroinflammation, we evaluated the impact of CCT6 on glial responses.Iba1 and GFAP immunostaining indicated robust activation of microglia and astrocytes within the spinal cord of SOD1^G93A^ mice, whereas CCT6 expression profoundly attenuated this reactive gliosis (Figure 4K-M). This reflects a targeted attenuation of neuroinflammation in areas most vulnerable to SOD1^G93A^-induced pathology. Consistent with previous pathological characterizations of SOD1^G93A^ mice, we also detected prominent glial reactivity across the brainstem, brain regions enriched with vulnerable motor-related nuclei that develop robust proteotoxic stress and neuroinflammation during disease progression^17^(Fig. S2A). Further histological analysis demonstrated that CCT6 overexpression markedly mitigated microgliosis and astrogliosis in midbrain and caudal brainstem tissues of SOD1^G93A^ animals. In contrast, the aggrephagy-deficient CCT6 I515A mutant failed to suppress glial activation in these supraspinal regions (Fig. S2B-2E). Thus, CCT6-dependent aggrephagy alleviates reactive gliosis not only in the lumbar spinal cord but also in higher-order motor-relevant supraspinal compartments. These results demonstrate that selective clearance of SOD1^G93A^ aggregates by CCT6 not only mitigates proteotoxicity and preserves motor neurons, but also suppresses secondary neuroinflammatory responses.

### CCT6 remodels the spinal cord microenvironment and attenuates neuroinflammatory signaling in SOD1^G93A^ Mice

To determine the cellular landscape of the ALS spinal cord after CCT6 expression, we performed single-nucleus RNA sequencing of lumbar spinal cords from male and female SOD1^G93A^ mice treated with AAV-GFP or AAV-CCT6 at postnatal week^18^. Major central nervous system cell types, including astrocytes (Ast), endothelial cells (Endo), microglia(Micro), neurons (Neu), oligodendrocytes (OL), oligodendrocyte progenitor cells (OPC), and pericytes (PC), were identified using canonical marker genes (Figure 5A, Fig. S3A and Supplementary Table 2). CCT6 expression altered the cellular composition of the SOD1^G93A^ spinal cord, characterized by remodeling of neuronal and glial compartments, including a reduction in the relative abundance of microglia and changes in astrocytic and neuronal populations (Figure 5B). These data suggest that CCT6 reshapes the diseased spinal cord microenvironment at the single-cell level.

**Figure 5.**
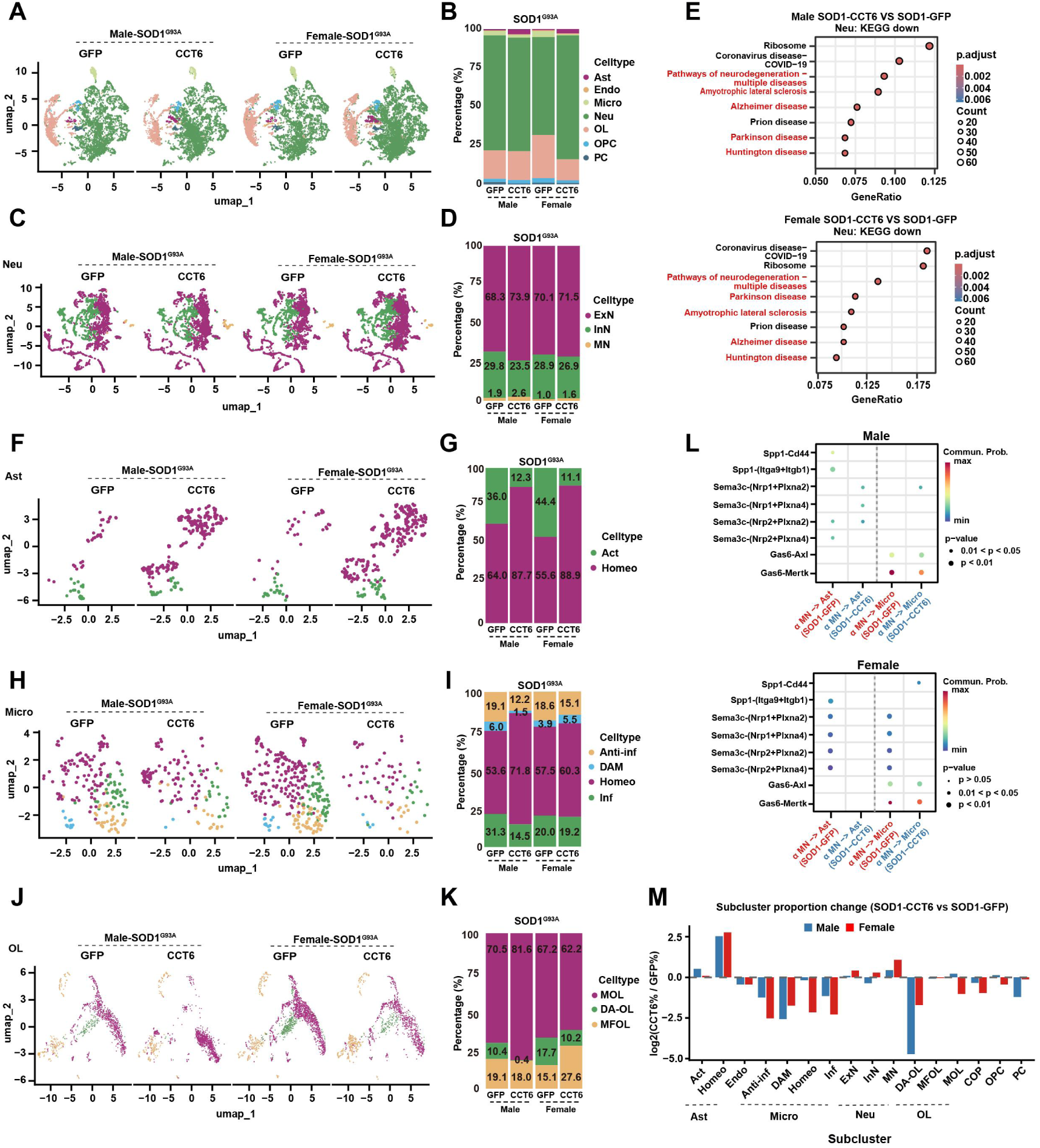
CCT6 reshapes the spinal cord cellular landscape in SOD1^G93A^ mice. **(A)** UMAP plot displaying identified cluster of cell types from snRNA-seq analysis of spinal cord from SOD1^G93A^ injected with AAV-GFP and AAV-CCT6 of both male and female mice. **(B)** Stacked bar graph exhibiting normalized percent of cells per subcluster in snRNA-seq analysis of SOD1^G93A^ injected with AAV-GFP and AAV-CCT6 of both male and female mice. **(C)** UMAP plot displaying identified neuron cell types from snRNA-seq analysis of spinal cord from SOD1^G93A^ injected with AAV-GFP and AAV-CCT6 of both male and female mice. **(D)** Stacked bar graph exhibiting normalized percent of cells per neuron subcluster in snRNA-seq analysis of SOD1^G93A^ injected with AAV-GFP and AAV-CCT6 of both male and female mice. **(E)** Dot plot depicting KEGG enrichment analysis for downregulated DEGs in neuron cell in snRNA-seq analysis of SOD1^G93A^ injected with AAV-GFP and AAV-CCT6 of both male and female mice. **(F)** UMAP plot displaying identified astrocyte cell types from snRNA-seq analysis of spinal cord from SOD1^G93A^ injected with AAV-GFP and AAV-CCT6 of both male and female mice. **(G)** Stacked bar graph exhibiting normalized percent of cells per astrocyte subcluster in snRNA-seq analysis of SOD1^G93A^ injected with AAV-GFP and AAV-CCT6 of both male and female mice. **(H)** UMAP plot displaying identified microglia cell types from snRNA-seq analysis of spinal cord from SOD1^G93A^ injected with AAV-GFP and AAV-CCT6 of both male and female mice. **(I)** Stacked bar graph exhibiting normalized percent of cells per microglia subcluster in snRNA-seq analysis of SOD1^G93A^ injected with AAV-GFP and AAV-CCT6 of both male and female mice. **(J)** UMAP plot displaying identified oligodendrocyte-lineage subclusters from snRNA-seq analysis of spinal cord from SOD1^G93A^ injected with AAV-GFP and AAV-CCT6 of both male and female mice. **(K)** Stacked bar graph exhibiting normalized percent of cells per oligodendrocyte-lineage subcluster in snRNA-seq analysis of SOD1^G93A^ injected with AAV-GFP and AAV-CCT6 of both male and female mice. **(L)** CellChat analysis of selected ligand-receptor interactions involved in alpha motor neuron-to-glia communication in SOD1-CCT6 versus SOD1-GFP groups in male and female mice. **(M)** Bar plot showing the relative change in subcluster proportions between AAV-CCT6– and AAV-GFP-treated SOD1^G93A^ mice. Values are shown as log2-transformed ratios of cell proportions in SOD1-CCT6 versus SOD1-GFP groups. Blue and red bars represent male and female mice, respectively. Abbreviations: Ast, astrocyte; Endo, endothelial cell; Micro, microglia; Neu, neuron; OPC, oligodendrocyte progenitor cell; OL, oligodendrocytes; PC, pericytes; ExN, excitatory neurons; InN, inhibitory neurons; MN, motor neurons; Homeo, homeostatic astrocyte/microglia; Act, activated astrocyte; Inf, inflammatory microglia; Anti-inf, anti-inflammatory microglia; DAM, disease-associated microglia; MOL, mature oligodendrocytes; DA-OL, disease-associated oligodendrocytes; MFOL, myelin-forming oligodendrocytes; α MN, alpha motor neuron; COP, committed oligodendrocyte precursor cells.

Because progressive motor neuron degeneration is a defining pathological feature of ALS, we next examined neuronal populations. CCT6-treated mice showed an increased overall proportion of motor neurons (MN) compared with GFP-treated controls (Figure 5C,D and Fig. S3B), consistent with the preservation of spinal motor neurons observed histologically (Figure 4G,H). KEGG enrichment analysis of neuronal genes revealed downregulation of neurodegenerative disease pathways, including amyotrophic lateral sclerosis and other neurodegeneration-related terms (Figure 5E), suggesting attenuation of disease-associated neuronal transcriptional programs.

Neuroinflammation and reactive gliosis are central components of ALS pathogenesis and contribute to non-cell-autonomous motor neuron injury^19^. We therefore assessed whether CCT6 modulates reactive glial states in the SOD1^G93A^ spinal cord. Astrocyte subclustering identified homeostatic astrocytes (Homeo), marked by Grid2 and Nrxn1, and activated astrocytes (Act), marked by Gfap and Vim (Fig. S3C). CCT6 expression increased the relative proportion of homeostatic astrocytes and reduced activated astrocytes, indicating a shift away from a reactive astrocytic state (Figure 5F,G). In the microglial compartment, CCT6 increased the relative representation of homeostatic microglia (Homeo) marked by P2ry12, while reducing the overall abundance of inflammatory (Inf) and disease-associated microglial (DAM) populations (Figure 5H,I and Fig. S3D).

We also examined oligodendrocyte-lineage cells, which have been implicated in ALS-associated myelin and metabolic dysfunction. Oligodendrocyte subclustering identified mature oligodendrocytes (MOL), myelin-forming oligodendrocytes (MFOL), and disease-associated oligodendrocytes (DA-OL) marked by genes such as Klk6, B2m, and Serpina3n (Fig. S3E). CCT6 expression reduced disease-associated oligodendrocytes, while homeostatic astrocytes and motor neuron populations were relatively enriched (Figure 5J,K). Together, these findings indicate that CCT6 broadly remodels the SOD1^G93A^ spinal cord toward a more homeostatic cellular microenvironment, consistent with recent single-nucleus transcriptomic studies implicating altered glial states in ALS spinal cord pathology^20^.

A recent study showed that disease-associated communication between motor neurons and glial cells is enhanced in the disease state^21^. To test whether CCT6 could alter this pathological feature, we focused on alpha motor neurons (α MN), which are the most vulnerable subtype in ALS, and used CellChat to analyze ligand-receptor pairs related to alpha motor neuron-to-glia signaling that have been previously reported to be increased in ALS^21^, including Gas6–Mertk, Gas6–Axl, Sema3c–Nrp/Plxna complexes, Spp1–Cd44, and Spp1–Itga9/Itgb1. Motor neuron subtypes were annotated using subtype-enriched markers, including *Chat*, *Bcl6*, *Pard3b*, *Slc12a2*, and *Fn1*, allowing discrimination of α MN from gamma motor neuron (γ MN) and visceral sacral motor neuron (VS MN) populations (Fig. S3F,G). CellChat analysis showed that CCT6 overexpression attenuated these disease-associated alpha motor neuron-to-glia interactions most prominently in female SOD1^G93A^ mice (Figure 5L). In contrast, this reduction was less evident in males, consistent with the weaker behavioral and histological rescue effect observed in male mice.

Together, these single-nucleus transcriptomic analyses demonstrate that CCT6 expression remodels the SOD1^G93A^ spinal cord microenvironment by preserving motor neuron populations, promoting homeostatic astrocytes, reducing inflammatory and disease-associated glial states (Figure 5M), and attenuating disease-associated alpha motor neuron-to-glia signaling especially in females. These cellular and molecular changes provide a transcriptomic basis for the protective effects of CCT6 in ALS pathology.

## Discussion

Disruption of proteostasis is a defining feature of amyotrophic lateral sclerosis (ALS), characterized by the accumulation of misfolded protein aggregates including SOD1, TDP-43, FUS and C9orf72-derived dipeptide-repeat proteins. Among these, mutant SOD1 was the first genetic cause of familial ALS to be identified and remains one of the most prevalent causes of inherited ALS in Asian populations. The progressive accumulation of misfolded SOD1 contributes to motor neuron degeneration, synaptic dysfunction and neuroinflammation, highlighting aggregate clearance as an attractive therapeutic strategy.

Dysfunction of autophagy has been implicated in the pathogenesis of various neurodegenerative diseases^22^. Most previous approaches sought to enhance aggregate removal by globally stimulating the autophagy–lysosome system. For example, overexpression of TFEB, a master regulator of lysosomal biogenesis and autophagy, promotes widespread activation of the degradative machinery and reduces mutant SOD1 burden in ALS mouse models^23^. Similarly, pharmacological autophagy inducers such as rapamycin have been extensively employed to enhance autophagic flux and facilitate aggregate degradation in neurodegenerative disease models^24^. These studies collectively support the concept that boosting intracellular clearance pathways can reduce pathogenic protein accumulation.

However, global activation of autophagy is accompanied by important limitations. Rapamycin exerts its effects through inhibition of mTOR, a central regulator of cellular growth, metabolism and synaptic plasticity. Consequently, prolonged mTOR suppression may compromise neuronal function and impair muscle protein synthesis, two processes already vulnerable in ALS^25^. More broadly, increasing autophagosome biogenesis does not necessarily translate into efficient substrate clearance when lysosomal capacity is impaired. Indeed, evidence from multiple neurodegenerative disease models suggests that excessive autophagy induction under conditions of defective lysosomal degradation can exacerbate pathology by generating degradative demand that exceeds lysosomal processing capacity^26,27^. Such an imbalance may ultimately accelerate lysosomal exhaustion and cellular dysfunction. Consistent with this notion, rapamycin treatment has been reported to worsen motor neuron degeneration and muscle atrophy in certain ALS mouse models^28^.

Our findings suggest an alternative therapeutic paradigm. Rather than globally amplifying autophagic activity, CCT6 functions as a selective aggrephagy receptor that directly couples pathogenic SOD1 aggregates to the autophagic degradation machinery. This mechanism enables preferential targeting of the toxic protein species while avoiding broad activation of non-selective autophagy pathways. By concentrating degradative capacity on disease-causing aggregates, CCT6-mediated aggrephagy may achieve efficient aggregate clearance with reduced metabolic burden and fewer adverse consequences associated with systemic autophagy activation. These observations position CCT6 as a potentially safer and more precise therapeutic strategy for ALS and highlight the broader therapeutic potential of cargo-selective autophagy in neurodegenerative disease. Notably, SOD1 delivered to lysosomes via the selective autophagy receptor TP53INP1 retains its normal enzymatic function and supports lysosomal homeostasis^29^, whereas the CCT6 pathway described here specifically clears misfolded, aggregation-prone SOD1. The therapeutic efficacy of CCT6 extends beyond the intrinsic clearance of aggregates within motor neurons, profoundly reorganizing the multicellular ecosystem of the ALS spinal cord. Accumulating evidence emphasizes that ALS is a non-cell-autonomous disease, wherein the progressive entrainment of reactive, neurotoxic glial states severely accelerates motor neuron demise. Recent landmark single-cell transcriptomic studies, such as those by Zelic et al., have established that the transition of microglia and astrocytes from homeostatic to disease-associated phenotypes (DAM and activated astrocytes) serves as a principal driver of sustained neuroinflammation^20^. Our single-nucleus RNA profiling advances this paradigm by demonstrating that CCT6-mediated aggrephagy effectively reverses this pathological trajectory. Rather than simply lowering aggregate burden, CCT6 expression markedly contracted the inflammatory and disease-associated microglial (DAM) cohorts while expanding the homeostatic glial populations. This systemic shift away from a reactive neuroinflammatory state implies that resolving intracellular proteotoxicity through a selective receptor is sufficient to restore the surrounding microenvironmental homeostasis, providing a transcriptomic explanation for the robust suppression of reactive gliosis observed in our histological analyses.

An additional finding emerging from our in vivo studies is the sex-dependent magnitude of the therapeutic response to CCT6. Although CCT6 significantly extended survival in both male and female SOD1^G93A^ mice, the benefit was more pronounced in females. Our snRNA-seq analyses, particularly the CellChat communication profiling, offer a deeper, interactome-level resolution to the observed sex-dependent therapeutic outcomes of CCT6. CCT6 expression explicitly attenuated pathological signaling axes, such as Gas6-Mertk/Axl and Spp1-Cd44/integrin complexes, most prominently in female SOD1^G93A^ mice. This observation is particularly noteworthy given the well-established sex bias in ALS, in which males exhibit a higher disease incidence and generally poorer prognosis than females^30^. Experimental evidence has implicated sex hormones, especially estrogen, as important modifiers of disease susceptibility and progression. In SOD1^G93A^ mice, ovariectomy accelerates disease progression, whereas administration of 17β-estradiol delays symptom development and improves survival, supporting a neuroprotective role for estrogen signaling in ALS^31,32^.

The mechanisms underlying the enhanced efficacy of CCT6 in female mice remain to be determined. However, estrogen has been reported to promote autophagic flux, regulate proteostasis, and suppress neuroinflammatory responses^33,34^, raising the possibility that sex-dependent hormonal signaling may influence the efficiency of CCT6-mediated aggregate clearance. Whether estrogen directly modulates aggrephagy receptor expression, autophagosome maturation, or lysosomal function warrants further investigation. More broadly, our findings suggest that biological sex may be an important determinant of therapeutic responsiveness to aggrephagy-based interventions.

The therapeutic advantages of CCT6-mediated aggrephagy become particularly evident when compared with previously characterized autophagy receptors implicated in ALS. Notably, mutations in two established selective autophagy receptors, p62 and OPTN, have been genetically linked to ALS, underscoring the importance of cargo-selective degradation pathways in disease pathogenesis^35,36^. Consistent with this notion, p62 accumulates together with FUS– and TDP-43-containing ubiquitinated inclusions in spinal motor neurons from ALS patients, and enhanced p62 expression can facilitate the clearance of cytoplasmic TDP-43 aggregates in cellular models by promoting recognition of ubiquitinated cargo^37,38^. However, the role of p62 in SOD1 proteinopathy appears considerably more complex. In contrast to its beneficial effects on TDP-43 pathology, p62 overexpression promotes SOD1 aggregation in NSC34 cells and unexpectedly accelerates disease onset while shortening survival in SOD1^H46R^ mice^39,40^. These observations suggest that not all aggregate receptors are equally suited for the clearance of distinct pathogenic substrates and highlight the need for cargo-specific aggrephagy mechanisms.

OPTN has recently emerged as another promising therapeutic target. AAV-mediated OPTN delivery restored autophagic flux and mitophagy in SOD1^G93A^ mice and modestly extended survival^14^. However, this study was performed exclusively in female animals, leaving the efficacy of OPTN in males unresolved. By comparison, CCT6-mediated aggrephagy produced a substantially greater therapeutic benefit. AAV-mediated CCT6 delivery extended survival of female SOD1^G93A^ mice by 19.5 days, exceeding the benefit reported for OPTN in the same sex. Moreover, CCT6 treatment significantly prolonged survival in male mice, demonstrating efficacy across both sexes. Together, these findings suggest that selective targeting of SOD1 aggregates through CCT6 may represent an additional therapeutic avenue, complementing existing receptor-based strategies.

An equally important consideration is the timing of therapeutic intervention. Most emerging gene-based therapies for ALS, including RNAi-mediated SOD1 silencing and OPTN overexpression strategies, have demonstrated efficacy primarily when administered before symptom onset^14,41^. Although such preventative paradigms provide valuable proof of concept, they do not adequately model the clinical reality of ALS, in which diagnosis typically occurs only after substantial motor neuron loss and neuromuscular dysfunction have already developed. Therapies capable of modifying disease progression after symptom onset are therefore likely to possess substantial translational relevance. Notably, CCT6 expression in our study was initiated after the appearance of overt clinical symptoms in SOD1^G93A^ mice, yet still conferred significant survival benefits. These results suggest that CCT6-mediated aggrephagy retains therapeutic efficacy in an established disease setting and therefore may offer a more clinically feasible treatment strategy.

## Materials and methods

### Cell Culture and Gene Expression

Human SH-SY5Y, HMC3, SVG P12, and 293T cell lines were maintained in Dulbecco’s Modified Eagle Medium (DMEM, Gibco) supplemented with 10% fetal bovine serum (FBS, Gibco) at 37 °C in a humidified atmosphere containing 5% CO₂. Cells were used for cycloheximide (CHX) chase assays, immunofluorescence, and biochemical analyses. Transfections were performed using polyethylenimine (PEI; Polysciences, Inc.) for 293T cells, and LipoMax (Sudgen) for SH-SY5Y, HMC3, and SVG P12 cells. siRNA-mediated gene knockdown employed Lipofectamine RNAiMAX (Invitrogen) according to the manufacturer’s protocol.

Primary cortical neurons were isolated from postnatal wild-type mice, enzymatically dissociated with 0.25% trypsin-EDTA (Life Technologies) at 37 °C for 15 min, and washed with HBSS containing 5 mM HEPES, 20 mM D-glucose, and 2% FBS. Cells were mechanically dissociated, plated on poly-D-lysine-coated coverslips at 5×10⁴–10⁵ cells/cm², and maintained in Neurobasal-A medium (Life Technologies) supplemented with 2% B-27 and 2 mM GlutaMAX. Adeno-associated virus (AAV) was applied at day in vitro (DIV) 3.

### Animals

SOD1^G93A^ transgenic mice (Jackson Laboratories, stock #004435) on a C57BL6 background were housed under a 12-hour light/dark cycle with ad libitum access to food and water. Disease onset occurs at ∼3 months of age, with progression to end-stage by 4–5 months. All procedures were conducted in compliance with Institutional Animal Care and Use Committee (IACUC) guidelines of Tsinghua University, including both male and female mice for all analyses.

### Plasmids and siRNA

SOD1 cDNA was amplified from HEK293T cells, and the G93A variant was generated via site-directed mutagenesis. Genes encoding CCT subunits (CCT1–8) were cloned into FUGW vectors with distinct N-terminal tags. Site-directed mutagenesis was performed using PCR-based methods. ATG8 family proteins were cloned into mammalian expression plasmids.

For siRNA-mediated knockdown, the following human ATG5 or CCT6-targeting sequences were used:

siATG5-1: 5′-AACCUUUGGCCUAAGAAGAAA-3′

siATG5-2: 5′-CUAGGAGAUCUCCUCAAAGAA-3′

siATG5-3: 5′-AAGACUUACCGGACCACUGAA-3′

siCCT6 3’UTR-1: 5′-UCACUUUGCAGUCUUCAAGAU-3′

siCCT6 3’UTR-2: 5′-AUAAAAGACCUGCUUUAUGUG-3′

AllStars Negative Control siRNA (GenePharma) served as a non-targeting control.

### TurboID-Mediated Proximity Labeling

SH-SY5Y cells stably expressing SOD1 WT or SOD1 G93A fused to TurboID were incubated with 50 µM biotin for 10 min at 37 °C. Cells were washed thrice with ice-cold PBS and lysed in RIPA buffer supplemented with 1 mM DTT, protease and phosphatase inhibitors, and PMSF. Lysates were centrifuged at 15,000×g for 15 min at 4 °C. Supernatants were incubated with streptavidin magnetic beads overnight at 4 °C. After washing, bound proteins were analyzed by mass spectrometry.

### ThT-based seeding assay

ThT aggregation assays were performed as described by Chia *et al*^42^. Spinal cord homogenates (10% w/v) from WT, SOD1, SOD1+CCT6, and SOD1+I515A mice were prepared in PBS. ThT aggregation assays were performed in 96-well plates containing 10 µM recombinant SOD1 (MCE), 10 µM ThT, 20 mM Tris (pH 4.0, 0.5 M GdnHCl), and 2 µL tissue homogenate as seed. Plates were incubated at 37 °C with shaking at 830 rpm, and fluorescence (Ex/Em = 450/485 nm) was measured every 12 h until a plateau was reached. Kinetic curves were fitted using the Boltzmann sigmoidal equation in GraphPad Prism. Lag time (t_lag_ = t_m_ - 2/k) and T_0.5_ (t_m_) were calculated to evaluate seeding activity, where tₘ is the time to half-maximal fluorescence and k is the apparent growth rate constant.

### CHX Chase Assay

Cells were transfected with the indicated plasmids and treated with 50 µg/mL cycloheximide (CHX) in the presence or absence of 0.5 µg/mL bafilomycin A1 (BafA1). Cells were harvested at designated time points for immunoblotting.

### Co-immunoprecipitation and Immunoblot

Co-immunoprecipitation was performed essentially as described before^43^. Briefly, 24 hours post-transfection, cells were harvested and lysed on ice for 30 minutes using co-IP buffer (50 mM Tris/HCl pH 7.4, 150 mM NaCl, 1 mM EDTA, 0.5% NP-40) supplemented with protease inhibitor cocktail. Lysates were centrifuged to remove insoluble debris. The clarified supernatants were incubated with specified agarose or magnetic beads under constant rotation at 4°C for 3 hours. Beads were subsequently washed five times with co-IP buffer, followed by elution in 2× SDS loading buffer. Immunoblot was performed as described previously^44^.

### Immunofluorescence

Immunofluorescence was performed as previously described^43^. Briefly, where permeabilization prior to fixation was required for soluble component extraction (as specified in figure legends), cells were treated with 40 µg/mL digitonin in PBS on ice for 5 min, washed once with ice-cold PBS, and fixed with 4% PFA for 20 min at room temperature. Otherwise, cells were washed with PBS and fixed directly with 4% PFA under the same conditions. Following fixation, all samples were permeabilized again with 50 µg/mL digitonin in PBS at room temperature for 10 min, blocked with 10% FBS in PBS for 1 h, and incubated with primary antibodies for 1 h. After three PBS washes, cells were stained with secondary antibodies for 1 h at room temperature. Confocal imaging was performed using laser scanning confocal microscopy, and quantitative analysis was carried out using ImageJ.

### Intravenous Injection

Detailed Intravenous Injection operation was performed in other essay^45^. Briefly, the mice were securely restrained using a dedicated immobilization device to ensure full exposure of the tail. 75% ethanol was used to ensure the expansion of the blood vessels at the tail. AAV buffered with PBS(2 × 10^11^ vg per mouse, 100 μL) was injected into one of the lateral tail veins with a 30G needle. Successful intravascular delivery was confirmed by transient blanching of the vein. The needle was then gently withdrawn, and light pressure was applied to the puncture site with sterile gauze for 10 seconds to achieve hemostasis. Following the procedure, the mice were returned to the housing cage to recover.

### Behaviour analysis

Open field test, rotarod, and grip strength test were used to measure the locomotor activity of the SOD1^G93A^ transgenic mice. A schematic overview of the in vivo experimental workflow is presented (Figure 3H). Age-matched WT littermates served as controls for comparative analysis. All mice were transferred to the experimental room and habituated for 1 h before behavioral testing. Experimenters performing behavioral assessments were blinded to the genotypic identities of the mice.

### Open filed test

Experiments were conducted in a 50×50×50 cm white acrylic open-field arena. A night vision camera mounted above the arena recorded all sessions via computer software. The arena was cleaned with 75% ethanol and dried before each trial. Individual mice were placed in the center and recorded for 20 min. Between trials, the arena was re-cleaned with ethanol to remove olfactory cues. EthoVision XT software analyzed locomotion (total distance and zone duration)^46^.

### Gait analysis

Gait analysis was performed using the CatWalk XT automated gait analysis system (Noldus, the Netherlands). The system quantifies a comprehensive panel of spatiotemporal and kinetic parameters, including stance duration, swing duration, step cycle (stand and swing), run speed (average body speed), paw pressure (max contact mean intensity), maximum contact area, and inter-paw distances. Prior to formal data acquisition, mice underwent daily habituation training at a fixed time for one week, with three traversals per session. To encourage voluntary crossing of the glass walkway, a goal box containing the animal’s own bedding was placed at the distal end of the runway. During recording, runs were considered compliant only if the run maximum variation in speed did not exceed 60%. Each mouse was recorded for at least three compliant runs, and all eligible trials were pooled for subsequent motor function analysis.

### Rotarod

The motor coordination of mice was assessed using a commercial rotarod system (Ugo Basile 47650 Rota-Rod, Italy) featuring a 3-cm diameter rotating rod. During acclimation, mice underwent three trials at a constant speed of 4 rpm with a 60-s cutoff to ensure consistent baseline performance. Following a 30-min rest period, acceleration trials were conducted wherein the rod speed increased from 4 to 40 rpm over a maximum duration of 300 s per trial (three trials total). Motor coordination was quantified using both the maximum latency to fall and the rotational speed at the time of falling^47^.

### Grip strength

Grip strength measurement is considered to be a simple, non-invasive, and clinically applicable method for evaluating upper extremity muscle strength^48^. Briefly, grip strength in all four limbs was measured using a rodent grip strength meter (YLS-13A D281330, China). The device was positioned horizontally, and mice were gently placed on the grasping plate after initiating measurement. The mice were pulled backward steadily by the tail until grip release occurred, with the system automatically recording the peak grip force. Three consecutive measurements were conducted at one-minute intervals for each test.

### Survival analyses

Body weight of mice was monitored weekly starting at week 15. The humane endpoint was defined as the inability to right within 15 seconds^49^, at which point mice were euthanized. Survival analysis was conducted using Kaplan–Meier methodology with log-rank (Mantel–Cox) testing in GraphPad Prism 7.00 to compare disease-free survival across groups.

### Immunohistochemistry

Mice were euthanized via intraperitoneal injection of avertin (300 mg/kg) and transcardially perfused with 1 × PBS. Brain and spinal cord tissues were collected, post-fixed in 4% paraformaldehyde overnight, cryoprotected in 30% sucrose for 24 h, and sectioned at 20 μm (brain) or 10 μm (spinal cord) using a freezing microtome (Leica CM1950). To ensure uniform processing, tissue sections from control and experimental groups were mounted on the same glass slides for subsequent staining and imaging.

For immunostaining, fixed sections were washed thrice with PBS, subjected to citrate-based antigen retrieval, and permeabilized in 0.3% Triton X-100/PBS for 30 min. After blocking with 10% BSA (Biorigin, 2 h, RT), sections were incubated with primary antibodies (4°C, overnight), washed, and stained with secondary antibodies (2 h, RT, dark). Slides were mounted using DAPI-containing mounting medium (abcam, ab104139) for imaging.

Primary antibodies or reagents for immunostaining were as follows: ChAT (rabbit, beyotime, AF6497), S100 (rabbit, Dako, Z0311), Neurofilament (rabbit, Biolegend, 837904), synapsin-1 (rabbit, Cell signaling, 5297S), GFAP (mouse, Cell signaling, 3670S), Iba1 (rabbit, Cell signaling, 17198S), α-Bungarotoxin (bosunlife, B00019). Secondary antibodies for staining were as follows: Goat anti-Rabbit IgG Alexa Fluor™ 568 (Invitrogen, A11011), Goat anti-Mouse IgG Alexa Fluor™ 568 (Invitrogen, A11004), Goat anti-Rabbit IgG Alexa Fluor™ Plus 647 (Invitrogen, A32733), Goat anti-Mouse IgG Alexa Fluor™ Plus 647 (Invitrogen, A32728), Goat anti-Mouse IgG Alexa Fluor™ Plus 488 (Invitrogen, A32723), Goat anti-Rabbit IgG Alexa Fluor™ Plus 488 (Invitrogen, A32731). For Thioflavin T (ThT) staining, a 10 mM stock solution was prepared by dissolving ThT in water. The stock solution was then diluted to a working concentration of 5 µM. Spinal cord sections were washed three times with PBS, followed by incubation with the 5 µM ThT solution for 10 minutes at room temperature. Subsequently, the sections were washed and imaged using a confocal microscope with a 445 nm excitation laser.

### Spinal motor neuron number quantification

For quantification of spinal motor neurons, ChAT^+^ neurons with intact DAPI^+^ nuclei in the lumbar ventral horn were counted bilaterally in 10-μm spinal cord sections. Neurons exhibiting irregular nuclear morphology were excluded. Data represent mean counts from ≥3 sections per mouse across biological replicates (n ≥ 3 mice/group) of matched age and genotype^50^.

### Neuromuscular junction (NMJ) analysis

For NMJ analysis, gastrocnemius muscles were microdissected into small bundles containing 2-3 muscle fibers^51^. Tissues were co-stained with antibodies targeting neurofilament and synapsin-1 (presynaptic markers) along with fluorophore-conjugated α-bungarotoxin (postsynaptic acetylcholine receptor label). Confocal imaging (Olympus FV3000, 20× objective) was performed. NMJ integrity was quantified by calculating the percentage of pre/post-synaptic overlap through manual analysis of 30-40 endplates per mouse.

### Single-nucleus RNA sequencing and data analysis

For each snRNA-seq sample, lumbar spinal cord tissue from three SOD1^G93A^ mice of the same sex and treatment group was pooled before submission for sequencing.

Single-nucleus RNA-sequencing libraries were prepared using the 10x Genomics Chromium platform and sequenced on an Illumina NovaSeq in 2 × 150-bp paired-end mode. Raw reads were processed using Cell Ranger (v9.0.1) and aligned to the mm10 mouse reference genome. Subsequent analyses were conducted using Seurat (v5.4.0) in R (v4.2.2). Nuclei with fewer than 200 detected genes, fewer than 500 UMIs, >5% mitochondrial transcripts, or >1% haemoglobin transcripts were excluded. Following normalization and PCA, samples were integrated using Harmony, clustered, and visualized using UMAP and t-SNE. Cell types were annotated based on established marker genes^20,52–54^, and putative doublets were manually identified and removed.

Differentially expressed genes were identified using Seurat, Kyoto Encyclopedia of Genes and Genomes (KEGG) pathway enrichment analysis was performed on differentially expressed genes identified in neuronal subpopulations. Mouse gene symbols were converted to Entrez gene identifiers using org.Mm.eg.db (v3.16.0), and enrichment analysis was conducted against the mouse KEGG database using clusterProfiler (v4.6.2). Pathway enrichment was assessed using a hypergeometric test, and pathways with Benjamini–Hochberg-adjusted *P* values below 0.05 were considered significant. Enriched pathways were visualized as dot plots using enrichplot (v1.18.4) and categorized according to the direction of differential expression.

Cell–cell communication was inferred using CellChat and CellChatDB.mouse, with interactions involving fewer than 10 cells excluded. Control and CCT6-treated datasets were compared for differences in interaction number and strength, and selected motor neuron–glia ligand–receptor interactions, including Sema3c–Nrp/Plxna, Gas6–Axl/Mertk, and Spp1–Cd44/integrin complexes, were visualized using bubble plots.

### Quantification and statistical analysis

Normally distributed data were analyzed using Student’s t-test for comparisons between two groups. Two-way ANOVA was employed to assess interactions between group differences and temporal changes, as well as comparisons across multiple groups. Survival differences were evaluated by Kaplan-Meier analysis with log-rank test. Data are presented as mean ± SEM. Statistical significance was denoted as *p < 0.05, **p < 0.01, ***p < 0.001, ****p < 0.0001, and ns (not significant). Sample sizes (n values) for each experiment are specified in the corresponding figure legends. All statistical analyses were performed using GraphPad Prism 7. **Data availability** Any additional information required to reanalyze the data reported in this paper is available from the Lead Contact upon request.

## Acknowledgement

The work is funded by National Key R&D Program of China (2024YFA1802601; 2025YFA1804303; 2025YFA0923003; 2021YFA0804802), National Natural Science Foundation of China (32225013; 32130023; 32622033; 32300624), Tsinghua University Dushi Program, New Cornerstone Science Foundation.

We thank Dr. Yi-Chang Jia (Tsinghua University) for SOD1G93A transgenic mice, Dr. Cai-Jing Lu (Rutgers University) for helpful suggestions on the study.

## Author contributions

X.M., M.Z. and L.G. conceptualized the study. X.M., Y.C., M.Z. and L.G. conceived the experiments and wrote the manuscript. X.M., Xi M., R.H., and Z.X. carried out the cell biology and biochemistry experiments. X.M. and Y.C. performed mouse and primary cell experiments. X.M., M.Z. and L.G. supervised the project and provided funding.

## Supplemental information

Supplementary Table 1. Comparative mass spectrometry data of proximity labeling for SOD1^WT^ and SOD1^G93A^.

Supplementary Table 2. Single-cell quality control statistics, cell type proportion analyses, neuronal differentially expressed gene (DEG) results, KEGG functional annotation, and cell-cell communication inferences via CellChat.

## Declaration of Generative AI Use

The authors declare that no generative AI tools were used in the creation of this manuscript.

## Abbreviations

AAV: adeno-associated virus
ALS: amyotrophic lateral sclerosis
ATG5: autophagy related 5
CCT: chaperonin-containing TCP1
CCT6: chaperonin containing TCP1 subunit 6
CHX: cycloheximide
co-IP: co-immunoprecipitation
DAM: disease-associated microglia
DEGs: differentially expressed genes
GFP: green fluorescent protein
LC3: microtubule-associated protein 1 light chain 3
LIR: LC3-interacting region
MN: motor neuron
NMJ: neuromuscular junction
OPTN: optineurin
ROS: reactive oxygen species
SOD1: superoxide dismutase 1
SQSTM1/p62: sequestosome 1
TRiC: TCP-1 ring complex
VLIR: V/L/I/R-containing LIR-like motif
WT: wild-type

## Supplemental Figures

**Figure S1.**
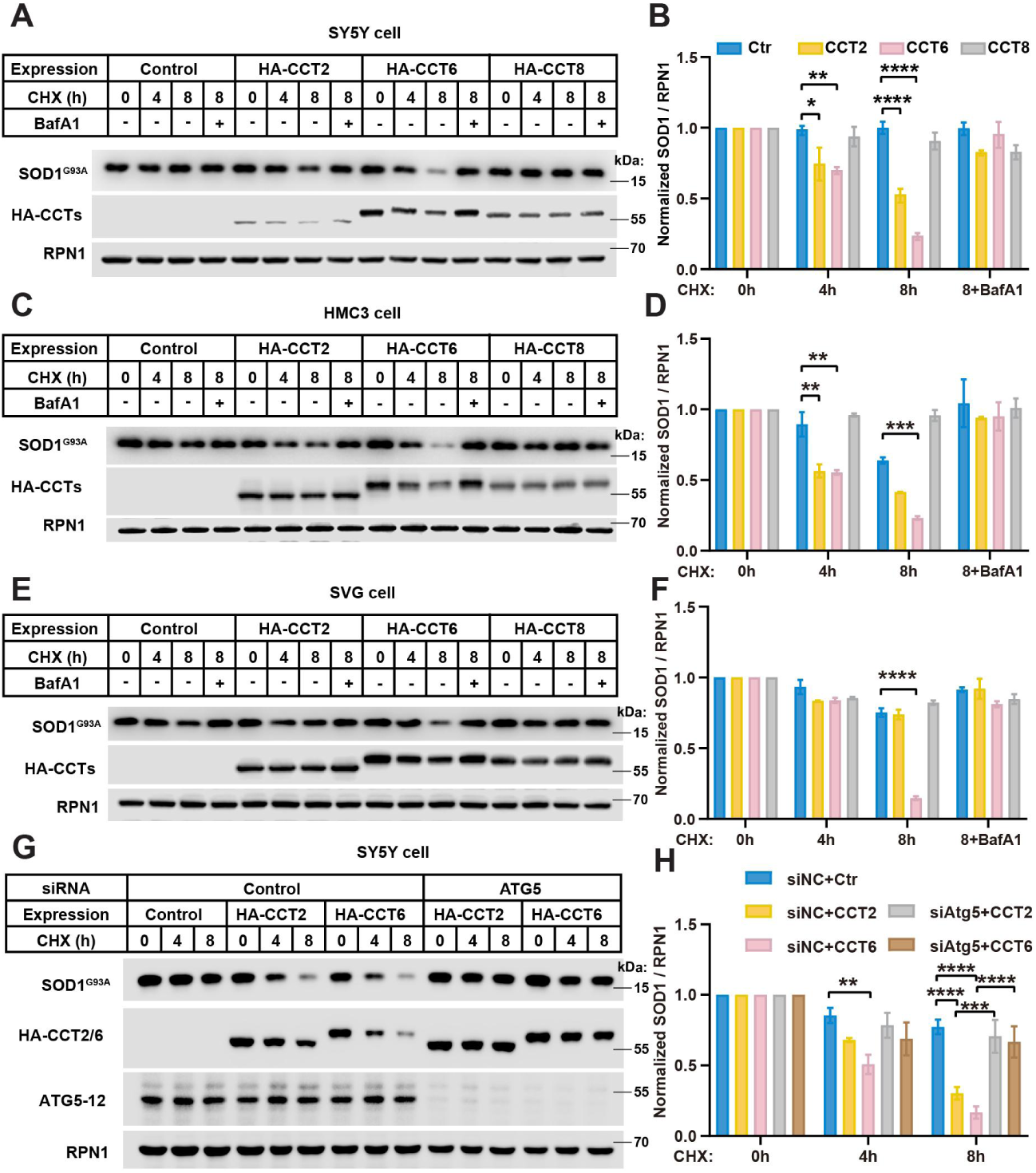
CCT6 has the strongest ability to promote the degradation of SOD1^G93A^ in different cell lines among all the TRiC subunits. **(A, C and E)** Turnover of the SOD1^G93A^ in CHX chase assay with CCT2 or CCT6 expression in SY5Y, HMC3, and SVG cells. **(B, D and F)** Quantification of normalized SOD1^G93A^ (mean ± SEM). p values were calculated with two-way ANOVA (two independent experiments). **(G)** Turnover of the SOD1^G93A^ in CHX chase assay with CCT2 or CCT6 ablating gene *ATG5* or not in SH-SY5Y cells. **(H)** Quantification of the normalized SOD1^G93A^ mutants in CHX chase assay (mean ± SEM). p values were calculated with two-way ANOVA (three independent experiments). *p < 0.05, **p < 0.01, ***p < 0.001, ****p < 0.0001.

**Figure S2.**
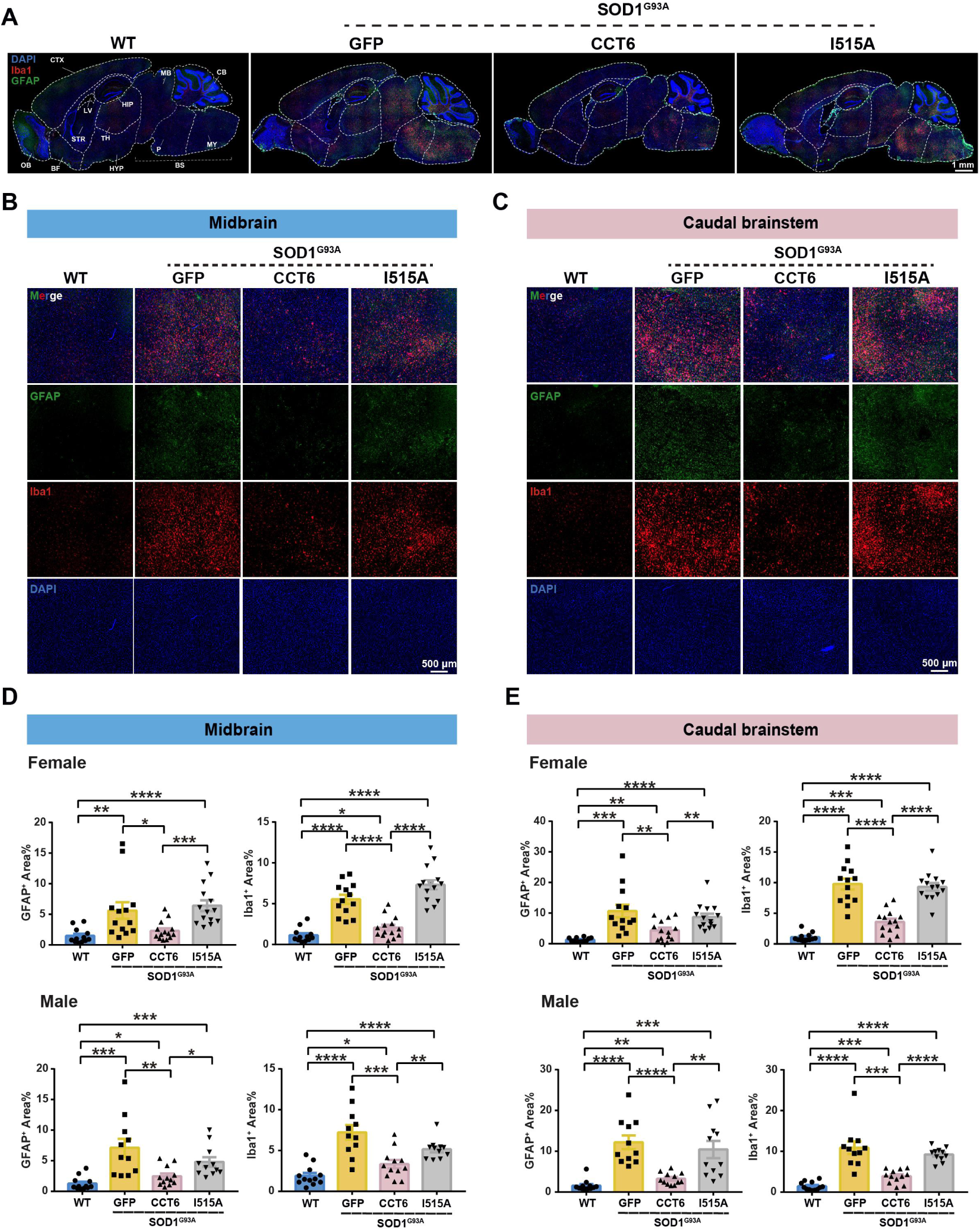
CCT6 attenuates reactive gliosis in the midbrain and caudal brainstem of SOD1^G93A^ mice. **(A)** Representative sagittal brain sections from WT mice and SOD1^G93A^ mice treated with AAV-GFP, AAV-CCT6 or AAV-CCT6-I515A, immunostained for GFAP (green) and Iba1 (red), with DAPI counterstaining (blue). Dashed lines delineate the major anatomical regions analyzed, including olfactory bulb (OB), cortex (CTX), hippocampus (HIP), lateral ventricle (LV), striatum (STR), basal forebrain (BF), thalamus (TH), hypothalamus (HYP), midbrain (MB), cerebellum (CB), pons (P), medulla (MY) and brainstem (BS). The brainstem comprises the midbrain, pons and medulla. Pons and medulla are collectively referred to here as the caudal brainstem. Scale bar, 1 mm. **(B, C)** Representative higher-magnification images of the midbrain (b) and brainstem (c) showing merged fluorescence and individual GFAP, Iba1 and DAPI channels. Scale bars, 500 μm. **(D, E)** Quantification of GFAP-positive area and Iba1-positive area in the midbrain **(D)** and brainstem **(E)** of female and male mice. n=12-14 for female; n=11-12 for male. Data are shown as mean ± SEM. P values were calculated using two-way ANOVA. *p < 0.05, **p < 0.01, ***p < 0.001, ****p < 0.0001.

**Figure S3.**
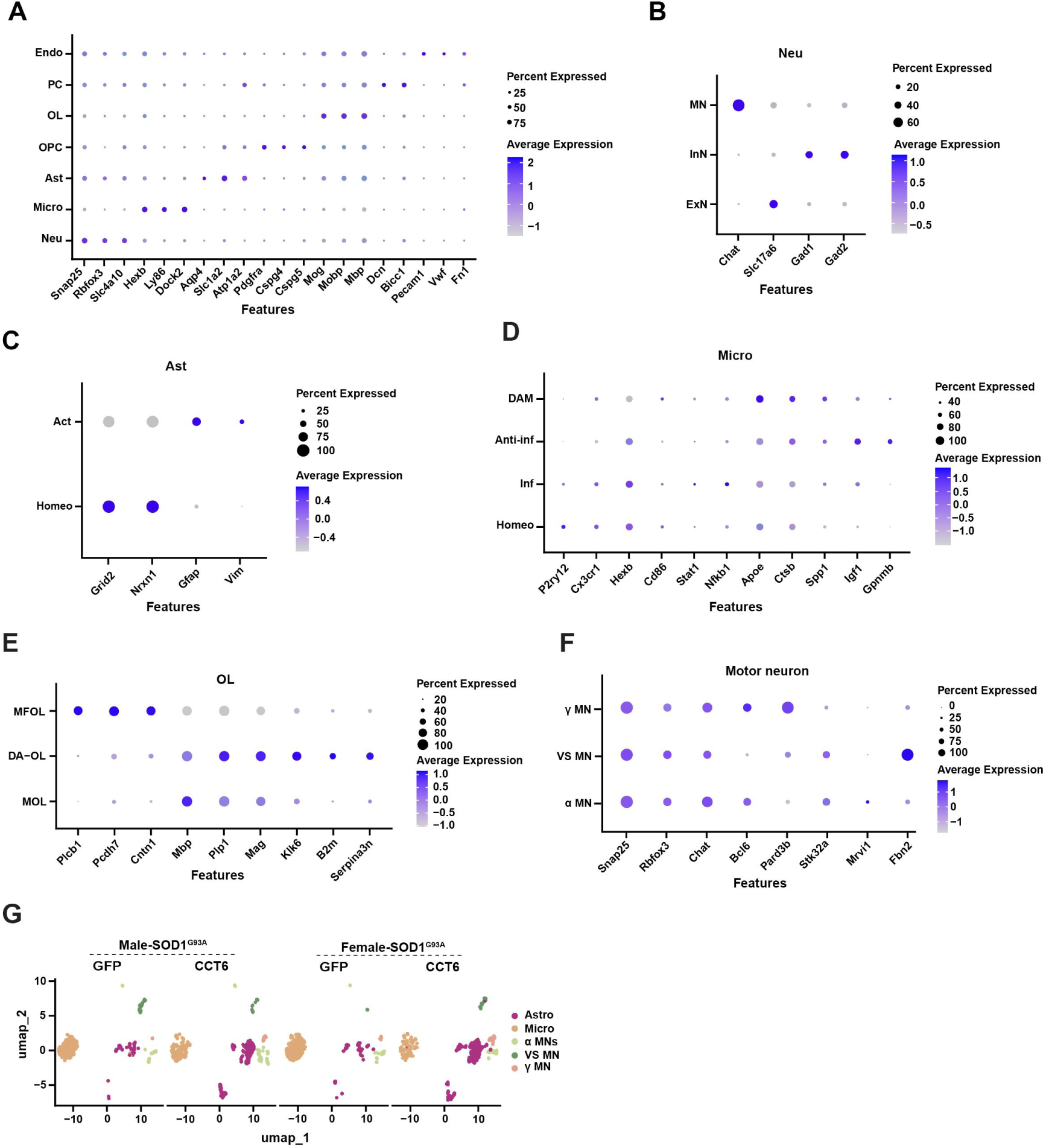
Cell Type Identification in SnRNA-seq Analysis. **(A)** Dot plot showing feature genes for identified cell types in snRNA-seq. **(B)** Dot plot showing feature genes for identified cell types of neuron subcluster in snRNA-seq. **(C)** Dot plot showing feature genes for identified cell types of astrocyte subcluster in snRNA-seq. **(D)** Dot plot showing feature genes for identified cell types of microglia subcluster in snRNA-seq. **(E)** Dot plot showing feature genes for identified cell types of oligodendrocyte-lineage subclusters in snRNA-seq. **(F)** Dot plot showing feature genes for identified cell types of motor neuron subtypes in snRNA-seq. **(G)** UMAP plots showing the distribution of astrocytes, microglia, and motor neuron subtypes across male and female SOD1^G93A^ mice treated with AAV-GFP or AAV-CCT6. Abbreviations: γ MN, gamma motor neuron; VS MN, visceral sacral motor neuron; Other Abbreviations are as defined in Fig.5

